# Modeling Tumors as Bounded, Engineered Ecological Communities as a Framework for Cancer

**DOI:** 10.64898/2026.11.25.769158

**Authors:** Kenneth J. Pienta, Gregory A. Hamilton, Sarah R. Amend, Joel S. Brown

## Abstract

Cancer is increasingly understood as an ecological and evolutionary process, with the tumor as an ecosystem and the patient as its planet. An ecologic model to describe and understand tumor growth in a patient can be found in prairie dog towns. Tumors generally have sharp boundaries and expand orders of magnitude more slowly than their intrinsic growth potential would allow. Within the tumor, cancer cells engineer their habitat through angiogenesis, acidification, and stromal remodeling, and affect the host disproportionate to their mass. Black-tailed prairie dogs (Cynomys ludovicianus) live in bounded colonies that engineer their habitat, deplete local resources, manage risk along sharp edges, and advance only 30–40 meters per year, far below their reproductive potential. We compare tumor expansion to prairie dog town expansion with a two-dimensional reaction-diffusion model in which niche construction raises effective growth rate and carrying capacity, and a saturating predation term creates safety in numbers and Allee-effects. The model produces diverse outcomes such as bounded tumors, tumor collapse from immune control, accelerated spread from ecological engineering, and tumors with soft invasion fronts. We then use game theory as a second layer to model the evolution of heritable traits including motility, niche construction, immune escape, and therapy resistance. We use a fitness-generating function to generate testable predictions resulting from the evolutionary (changes in trait values) and ecological (changes in population size and tumor burden) changes. Our models suggest that therapy interventions may be extended to include both tumor control tumor control, as well as tumor eradication.

## Introduction

Cancer is no longer treated only as a genetic disease of accumulated mutations; it is increasingly treated as an ecological and evolutionary process unfolding inside a patient (Pienta et al., 2008; Dujon et al., 2021). The patient is the cancer’s planet earth, and the tumor is an ecosystem within that biosphere (Kotler and Brown, 2020). In 1956, Huxley noted that a malignant tumor, once it crosses the threshold of autonomy, can be regarded as a new biologic species (Huxley, 1956). With this prescient claim, cancer cell populations have been analyzed as evolving species subject to heritable variation, a struggle for existence, and natural selection acting on their heritable strategies (Bukkuri et al., 2023; Pienta et al., 2020; Brown et al., 2023).

Within this reframe, ecological analogies have proliferated. Tumors have been compared to riparian ecosystems (Alfarouk et al., 2013), to coexisting communities along environmental gradients (Kotler and Brown, 2020), and, repeatedly, to invasive species. The invasive-species analogy has obvious appeal and a tractable mathematics (the Fisher-KPP reaction-diffusion equation gives a constant front velocity 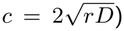) (Fisher, 1937; Skellam, 1951). Infamous invasive vertebrate species such as muskrats, rabbits, mink, grey squirrels, and cane toads spread at velocities of roughly 5–55 km per year (Phillips et al., 2006). The analogy appears to be clinically straightforward: tumors grow and invade, metastases disseminate and colonize, and therapies attempt eradication.

The invasive species analogy, however, may be misleading in ways that matter for therapeutic strategies. Measured tumor expansion is orders of magnitude below the intrinsic proliferation potential of cancer cells in a patient. A breast cancer that grows at 70–140% per day in unrestricted in vitro culture grows at roughly 0.1–0.6% per day in patients (Wang et al., 2023; Zhang et al., 2017b). Prostate cancer volume doubling times are on the order of years (Schmid et al., 1993). Even glioblastoma, the most aggressive common solid tumor, expands at roughly 1.4% volume per day (Stensjøen et al., 2015; Feucht et al., 2024). Tumors have distinct boundaries, deplete local resources to extreme levels, engineer their environments through neovascularization and acidification (Damaghi et al., 2021), impose risk on cells beyond those boundaries, and act as keystone species (one with an impact that is disproportionate to its abundance) within the host.

Black-tailed prairie dogs (*Cynomys ludovicianus*) live in colonies known as towns: bounded, socially structured aggregations of burrow systems on the short-grass prairie (Hoogland, 1995). Under unconstrained settings, towns could expand at roughly 27% per year, yet, in reality they expand at just 30–40 m per year (Todd and Martin, 2024; Milne-Laux and Sweitzer, 2006), orders of magnitude below the species’ intrinsic reproductive potential. Furthermore, towns have sharply defined edges. Within the town, prairie dogs depress local vegetation to bare soil and engineer the landscape through burrow systems that also recruit black-footed ferrets, burrowing owls, and rattlesnakes (Davidson et al., 2012; Duchardt et al., 2021). Prairie dogs use a structured alarm-call system to manage predation risk within and along town edges (Slobodchikoff et al., 1991) including different calls for different species of predator. Their populations crash episodically when sylvatic plague sweeps through (Eads and Biggins, 2015; Cully and Williams, 2001; Keuler et al., 2020). They are textbook keystone species and ecosystem engineers.

We propose that a prairie dog town is not an evocative metaphor for the tumor but is rather a bounded, engineered, spatially structured ecological model of it (Fig. 1). We have operationalized this model by organizing around a 2*D* reaction-diffusion partial differential equation (PDE) in which logistic growth is modulated by niche construction and braked by a saturating predation term (i.e., predator/immune/therapy response) that generates safety-in-numbers and Allee-effects.

**Figure 1.**
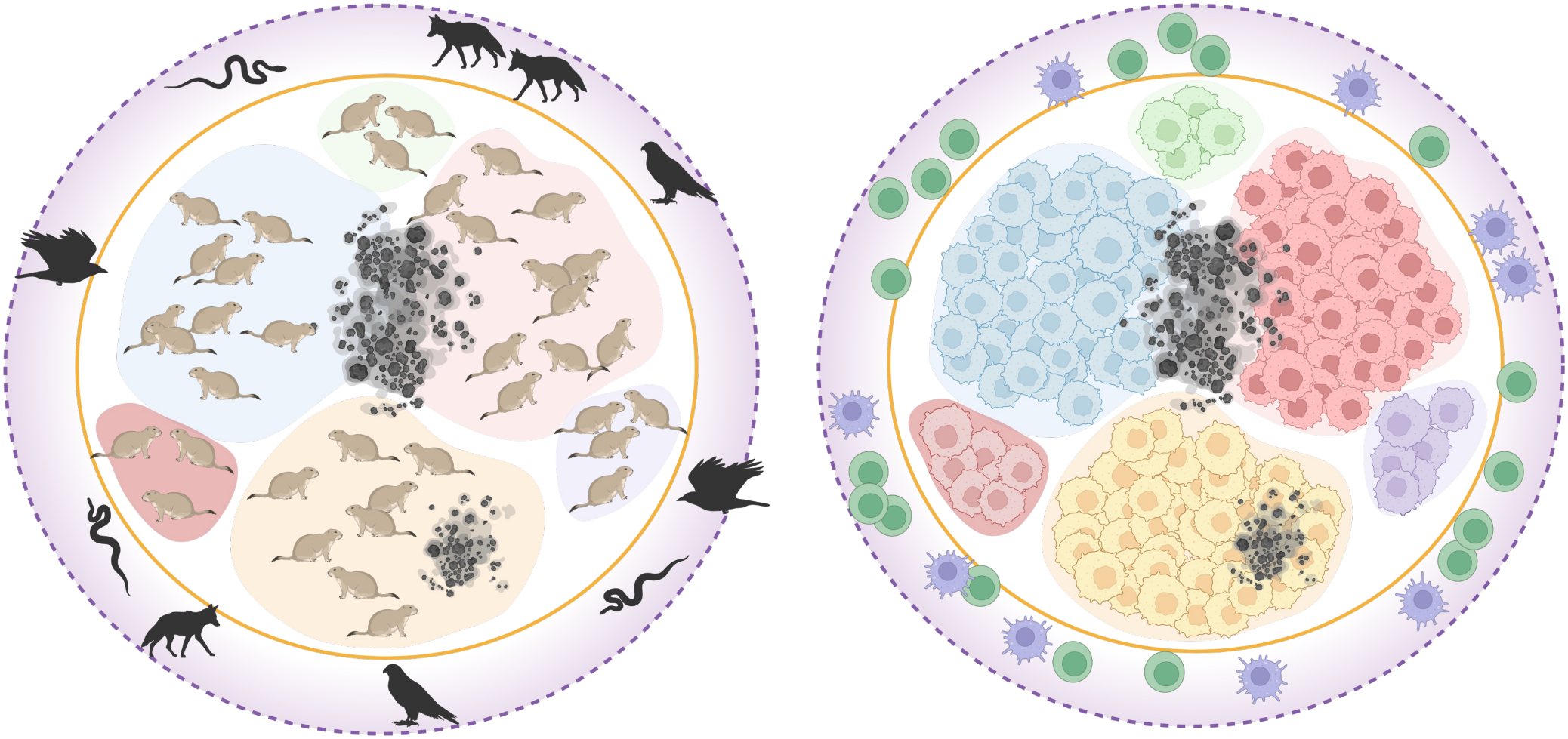
Town-as-tumor structural mapping. Side-by-side conceptual comparison of a prairie dog town and an invasive carcinoma. The mapped features (bounded edge, engineered structure, protected interior or resident compartment, edge risk or proliferative front, resource depression and hypoxia, predation and immune pressure, fragmented failure zones such as plague breaks or necrotic and therapy-damaged regions) are exactly the features the PDE (see Sec. 2) mechanizes: gradients in *N*, dynamics of *E*_*r*_ and *E*_*K*_, the saturating immune/predator term, and spatial heterogeneity in *D, K*, and *a*. Our central claim: the analogy is strongest where spatial structure and habitat engineering create ecological forces that govern community behavior.

To model phenotypic differentiation tied to environmental structure, we then promote the diffusion, growth, and niche construction fields to functions of heritable traits for spatially-distributed unimodal populations. Under limiting conditions, this adaptive dynamics approach couples the diffusive spatial degrees of freedom in the PDE with the Vincent-Brown G-function (Vincent and Brown, 2005; Brown and Vincent, 2008), as a model through which heritable traits evolve under ecological circumstances. We demonstrate this coupling generates markedly different dynamics at the tumor boundary, where spatial sorting drives the high motility phenotype and incremental benefit from niche construction. We conclude by discussing caveats and limitations of this modeling approach in the pursuit of calibrating against actual tumor dynamics. The Supplementary Material documents accompanying code for the trait-coupled PDE and educational simulators for the uncoupled G-function and PDE, respectively.

## A PDE Model of Bounded Population and Tumor Spread

### The model

Let *N* (***x***, *t*) denote population (or cancer-cell) density at point ***x*** := (*x, y*) and time *t* in a 2*D* habitat. Two niche-construction variables *E*_*r*_(***x***, *t*) and *E*_*K*_ (***x***, *t*) represent the degree to which the population has remodeled its local habitat to raise effective per-capita growth rate and carrying capacity, respectively. The full PDE is given by

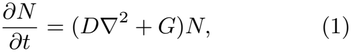

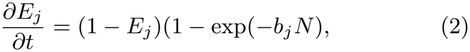

where *j* ∈ {*r, K*}. The term *G* is the per-capita fitness, written as the competition between a logistic growth term and Holling Type II term:

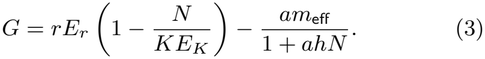

Here *D, r, K* are the diffusion, per-capita, and carrying capacity, respectively. The encounter rate for an “predator” (e.g., predator, immune cell, therapy) is denoted by *a*, while the “escape” parameter *ε* parametrizes the degree to which niche construction reduces realized predation pressure *m*_eff_ := *m*_0_*/*(1 + *ε*(*E*_*r*_ + *E*_*K*_ )*/*2), *m*_0_ is the baseline lethality (number × per-encounter mortality of the predator pool), *h* is the handling time per encounter, and *b*_*r*_, *b*_*K*_ are per-cell rates of niche construction modifying *r* and *K*, respectively. The predation term contributes to population saturation, i.e., safety in numbers, at high *N* . Combined with the growth term, this generates Allee-effects: small populations cannot escape predation; only above a threshold density does logistic growth dominate. In what follows we use “predation” to denote the impact of the Holling Type II term in both the prairie dog and tumor framing of the model.

Note that, in this formulation, only *N, E*_*r*_, *E*_*K*_ (and by extension, *m*_eff_) are time varying, spatial fields. We assume von Neumann boundary at some large distance *R* and initialize a radially symmetric Gaussian population density. The *E*_*r*_, *E*_*K*_ fields are initialized to constants, which permits us to work in polar coordinates: 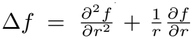 with von Neumann conditions at the origin *r* = 0. This simplification means that, in our analysis below, we defer exploration of non-radial heterogeneity which Eq. 1 generally supports. In Appendix D we discuss what possible effects are restricted by this approach and compare against a Cartesian simulation of both a radially symmetric and asymmetric configuration.

### What the PDE delivers conceptually

The model gives the prairie town-as-tumor reading a quantitative skeleton with five factors that map directly onto the biology:

- Spatial spread of *N* : limited diffusion captures the viscous chemostat character of solid tumors and prairie dog towns alike: cells/animals do not freely mix.
- Logistic growth: finite carrying capacity formalizes the observation that towns and tumors stop or slow as they fill their local habitat.
- Niche construction *E*_*r*_ and *E*_*K*_ : the population engineers and modifies its habitat. For prairie dogs this represents burrow systems and vegetation alterations. For cancer cells this includes angiogenesis, ECM remodeling, and acidification. Niche construction is bounded above but rises with cumulative population exposure (1 − exp(−*b*_*j*_*N* )).
- Adversarial safety in numbers: The saturating response experienced by predation introduces an Allee effect through safety in numbers. Small local populations are vulnerable to elimination from the “predator” while locally dense populations experience a reduced threat and are protected. Niche construction further suppresses *m*_eff_ via the escape term *ε*.
- Diffusion *D* as motility: *D* scales the rate at which the front of the prairie dog town or the tumor expands. A large *D* with weak niche construction recovers the Fisher-KPP invasion-front limit; a small *D* with strong niche construction produces a sharply edged town or tumor with a slow expansion but rapid growth of the population and rapid habitat changes directly behind the front.

### Instructive archetypes

Fig. 2A-D illustrates four archetypes that mark qualitatively different outcomes the PDE can produce. The solid curves show the population density *N* scaled by the effective carrying capacity *K*_eff_ := *KE*_*K*_ at timepoint *t* = 100, while the dashed curve shows the average niche field (*E*_*r*_ +*E*_*K*_ )*/*2 which modifies the effective predation *m*_0_. Fig. 2A shows a baseline archetype with moderate parameter values: the population reaches its carrying capacity directly behind the front. In Fig. 2B, high *r* and *D*, coupled with low *m*_0_, lead to a low density invasive front that sits below its carrying capacity before reaching the wavefront and is slow to develop its niche fields. Fig. 2C shows an archetype in Allee failure: despite an identical initial distribution to the other archetypes, high predation response coupled with an early diffusive flux drives the population to relative extinction. Fig. 2D shows a slower wave with strongly engineered niche fields that leads the wavefront.

**Figure 2.**
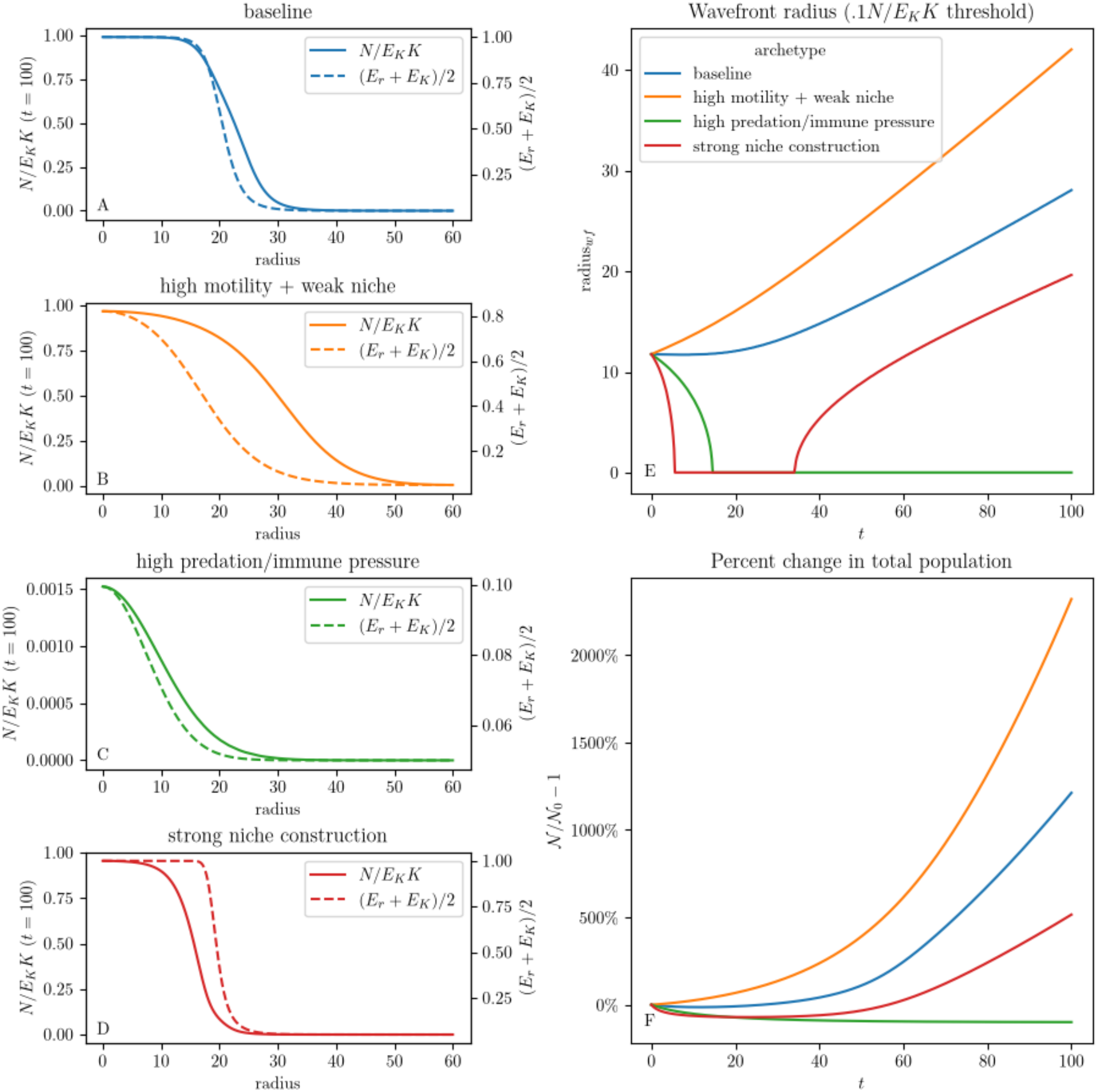
Archetypical behavior of density growth (A-D), niche construction (A-D), wavefront propagation (E), and total population evolution (F). Figs. A-D solid lines depict the density scaled by effective carrying capacity (*N/KE*_*K*_ ), while the dashed lines depict the average niche construction field. Fig. E shows the wavefront radius (10% of the *N/EK*_*E*_ field), with markedly different functional form across the four archetypes. Fig. F shows the progression of the percent change in total population against the initial total population, indicating the impact of a strengthened niche.

The corresponding wavefront radii are shown in Fig. 2E, wherein we take as the wavefront radius the smallest radius where the wave dips below 10% the relative population density *N/KE*_*k*_. The Allee failure for the “high immune pressure” archetype is manifest from the steep drop of its wavefront to effectively zero, while the “strong niche construction” archetype has an early drop due to the diffusive flux (low growth rate, plus the 1*/r* contribution of the Laplacian for small *r*). However, it recovers at intermediate time *t* ∼ 35 and settles at a constant velocity substantially lower than both the baseline and high motility archetypes. Fig. 2F shows percent change of the total population 𝒩(*t*) := ∫*NdA* against the initial total population 𝒩_0_ = 𝒩(*t* = 0) for the four archetypes. The “high motility” archetype has a higher total population due to radial scaling, but the “baseline” and “strong niche” archetype (Fig. 2D) outstrip its population at comparable wavefront radii.

The point of Fig. 2 is not to fit any specific patient or tumor; it is to show that the same PDE, with no change in functional form and only a change in parameters, produces four behaviors that match four well-recognized clinical and ecological phenotypes: indolent bounded growth, diffuse low-density infiltration, immune-suppressed micro-disease, and niche-engineered expansion. The PDE is a useful organizing framework even before it is calibrated to an individual patient. Calibration to imaging time series, immune-cell density, and stromal/ECM markers is an natural next step towards clinical applicability.

### Range Expansion as an Interaction-Mediated Process

Svenning and colleagues argued that classical range-expansion theory underestimates the role of biotic interactions. A species’ realized expansion velocity depends not only on its intrinsic growth and dispersal, but on the competitors, predators, mutualists, dispersers, and habitats it meets along the way (Svenning et al., 2014). We tailor their schematic to reflect the interactions intrinsic to cancer: realized growth *r*_eff_ ≈ *rE*_*r*_ − *m*_eff_*a* and effective dispersal *D*_eff_ at the wavefront (low *N* ) is throttled by the host environment and intra-tumor interactions, leading to a modified velocity 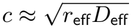.

- **Resource/vascular release**: angiogenesis, oxygen, and nutrient access modify *r* via clone birth and survival.
- **Public goods and habitat engineering**: acidification, ECM remodeling, stromal co-option and growth factors raise local fitness, modifying both (*r, b*_*r*_) and (*K, b*_*K*_ ).
- **Immune predation and therapy**: immune attack, cytotoxic drugs, and radiation reduce net reproductive success through modifying the predation terms. Strong immune pressure raises *m*_eff_ (when escape is low) and reduces realized front speed; saturating handling time *h* provides safety in numbers above a threshold density.
- **Resource exhaustion/necrosis**: hypoxia, acidosis, waste, and crowding depress realized proliferation, thereby modifying (*r, b*_*r*_), and (*K, b*_*K*_ ). In turn, resource exhaustion can subsequently impact dispersal *D*.
- **ECM tracks and stromal corridors**: collagen alignment, vessels, and nerves channel collective invasion, influencing *D* and driving advective terms in Eq. 1.
- **EMT, plasticity, and dispersers**: motile phenotypes seed new niches, but may trade off proliferation. This influences *b*_*r*_ and *D*; the interplay between motile phenotypes concentrating near the front despite a lower temporal fitness is discuss further in Sec. 3.
- **Physical confinement**: basement membrane, capsule, matrix density, and tissue boundaries slow spread, decreasing *D* through effective boundary constraints.
- **Adverse spatial heterogeneity**: patchy immune pressure, drug penetration, and hypoxia create mixed effects. The PDE accommodates spatial heterogeneity by promoting parameters *D, K, a* to fields; e.g., *D* → *D*(***x***, *t*).

An interaction-mediated framing provides a roadmap for therapeutic intervention, since treatment is a deliberate perturbation of this interaction lattice.

### G-Function Evolvability of PDE-Relevant Traits

The PDE takes its parameters as fixed. But *D, b*_*r*_, *b*_*K*_, *ε*, the effective handling-time advantage *h*, and the cell-level contributions to *r* and *K* are all heritable cellular traits. They evolve. The Vincent-Brown G-function (Vincent and Brown, 2005; Bukkuri et al., 2023) gives a natural framework for modeling the evolutionary dynamics of these traits. In the G-function paradigm, *G*(***v***; ***u***, *N, E*) is the per-capita fitness of an individual playing strategy ***v*** in a population with resident strategies ***u***, abundances *N*, and environmental circumstance *E*. The ecological dynamic tracks the abundance of each strategy, while the evolutionary dynamic moves the strategy ***u*** up its selection gradient, yielding:

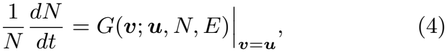

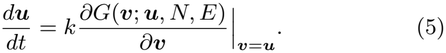

Here *k* sets the speed of evolution; in general, it scales with the heritable variance in the strategy set (Vincent and Brown, 2005). Strategies at evolutionarily stable strategy (ESS) maxima persist; off-ESS strategies decline. This methodology is easily extendable to both vector-valued G-functions (to incorporate inter-species dynamics) and, as we show below, environments that vary spatially and continuously.

Note that ***v*** is the strategy of a focal individual within the population whereas ***u*** denotes the actual strategy value of individuals within the population that occur at population size *N* . This distinction is necessary as the fitness of a focal individual is a function of its strategy, the strategies of others, and their population size. The appropriate fitness gradient to which natural selection responds is a change in fitness from a focal individual unilaterally changing its strategy from that of the group: ∂*G/*∂***v***|_***v***=***u***_. This dictates how the strategy of the group, ***u***, will change over time.

To leverage the G-function formalism in modeling the evolutionary dynamics of both tumors and prairie dog towns, one immediate extension of our reaction-diffusion PDE is to promote a set of static coefficients to scalar fields contingent on the strategy space. In particular, we assume at each spacetime point (***x***, *t*) a multivariate Gaussian distribution *φ*(***u, V*** ) with mean ***u*** = (*u*_0_, *u*_1_, *u*_2_) (the resident strategy) and small diagonal covariance ***V*** . Here ***V*** plays the equivalent role of the evolution speed *k* above. We select and promote three parameters (*D, b*_*r*_, *b*_*K*_ ) → (*D, b*_*r*_, *b*_*K*_ )(*v*) to scalar fields contingent on strategy ***v*** via element-wise logistic maps with steepness vector ***k***; i.e., *D*(*v*_0_) = *L*_0_(*v*_0_) = 2*D*_bare_*/*(1+exp(−*k*_0_*v*_0_)), etc.. Tying diffusion to trait space is a relatively new modification of known reaction-diffusion models built to model dispersal along invasion fronts (Bouin and Calvez, 2014; Bouin et al., 2012). We globally initialize ***u*** such that our scalar fields match the bare coefficients in the uncoupled PDE for each archetype enumerated above. The logistic maps allow our strategy space to retain Gaussianity, while the steepness vector ***k*** dictates how much PDE coefficients can shift under changes in strategy. We index *D, b*_*r*_, *b*_*K*_ as the zeroth, first, and second components of the strategy vectors, and use the subscript/superscript “bare” to denote values of parameters from the uncoupled PDE.

Along with promoting a subset of coefficients to scalar fields, we modify the growth and niche construction fields to allow for variability in the focal strategy’s fitness gradient

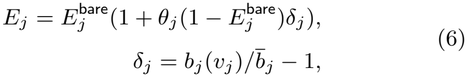

where *θ*_*j*_ ∈ [0, 1] denotes the share of niche or growth rate construction retained by ***v***. *E*_*j*_ remains equal to 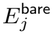 when averaging over the local strategy distribution, while the retained share term *θ*_*j*_ allows for evolutionary selection via ∂*G/*∂***v***|_***v***=***u***_. Under this formalism, at each point (***x***, *t*) we have population density *n*(***x***, *v, t*) such that *n* = *Nφ*(***v***; ***u***, *V* ). The strategy-resolved population density evolves as

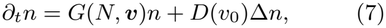

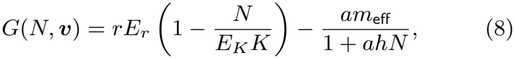

where *G*(*N*, ***v***) exactly corresponds to Eq. 3 with the modified *E*_*j*_ fields from Eq. 6. Integrating over the strategy distribution and taking zeroth and first moments yields

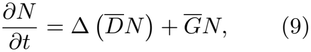

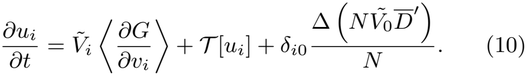

The term 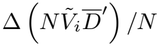, applicable only for the evolution of *D* (*δ*_0*i*_ = 1 if *i* = 0, and 0 otherwise), arises from our assumption that motility *D* is a cellular trait contingent on but not fixed by the environment, and corresponds to *spatial sorting* (Phillips and Perkins, 2019; Shine et al., 2011). The weighted Laplacian 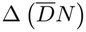 generates an *advective flux*, 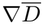, to enforce accumulation in regions of lower motility. Advective flux is therefore a consequence of how we model the motility heritability. The bar notation implies evaluating at the mean trait ***u***; for 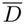 and 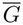 it corresponds to expanding *D* and *G* to first order in the variance respectively; i.e., 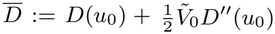. The niche fields *E*_*j*_ evolve just as in the uncoupled PDE, with *b*_*r*_, *b*_*K*_ evaluated at the mean trait ***u***:

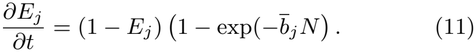

Eq. 10 includes a term *T*[*u*_*j*_ ] defined by

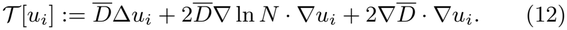

This *transport* term models dispersal and gene flow via diffusive and advective contributions on ecological timescales as scaled by *D* (Wickman et al., 2017), while the fitness gradient moves the trait distribution on evolutionary timescales, as scaled by the variance 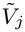. This combined effect is functionally similar to the *spatiotemporal fitness* most evident along invasion fronts (Phillips and Perkins, 2019). Due to diffusion generating a nonzero population at every location past *t* = 0, we gate the variance 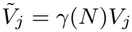 with a population term *γ*(*N* ) := *N/*(*N* + *N*_*c*_) to mitigate trait distributions shifting before a population above *N*_*c*_ (*N*_*c*_ ∼ 10^−4^) arrives. This is a phenomenological choice to partially address the “atto-fox” shifting strategy distributions from beyond the wavefront (Fowler, 2021).

In the Supplemental Materials we give a full derivation of equations Eqs. 9-12 and the conditions under which they reduce to the G-function in Eqs. 4-5 (Appendix A), model parameters for the archetypes shown (Appendix B), computational limitations (including alternative choices for the variance gate *γ*(*N* )) (Appendix C), and details for the fully-coupled PDE code and the two companion simulators (Appendix D).

In the coupled PDE framing, the G-function formalism tells us how the strategy distribution changes on an *evolutionary* timescale based on the existing strategies and environment, while the PDE tells us how such populations spatially spread on an *ecological* timescale. To wit: circumstances set the strategy via G-functions, strategies set the PDE parameters. Adaptive therapy (Gatenby et al., 2009; Gatenby, 2009; Zhang et al., 2017a; Cunningham et al., 2018) is most naturally framed as control of the G-function: clinicians choose *E* (drug doses, schedules) to steer the ESS away from rapid resistance and toward durable disease control.

Fig. 3A depicts the same archetypes as Fig. 2, but incorporating the G-function formalism. The “high predation” archetype remains in Allee failure, while for the other three archetypes there is distinct structure in the diffusion field *D* relative to its bare value (Fig. 3B): the percent change in *D* is lower in the interior and higher near the front (nearing 12.5% for the “strong niche construction” archetype). This stems from the convexity of the wavefront (Δ*N >* 0) driving up *D*, while the concave shoulder behind the wavefront diffuses the more motile population, leaving lower motility in the interior.

**Figure 3.**
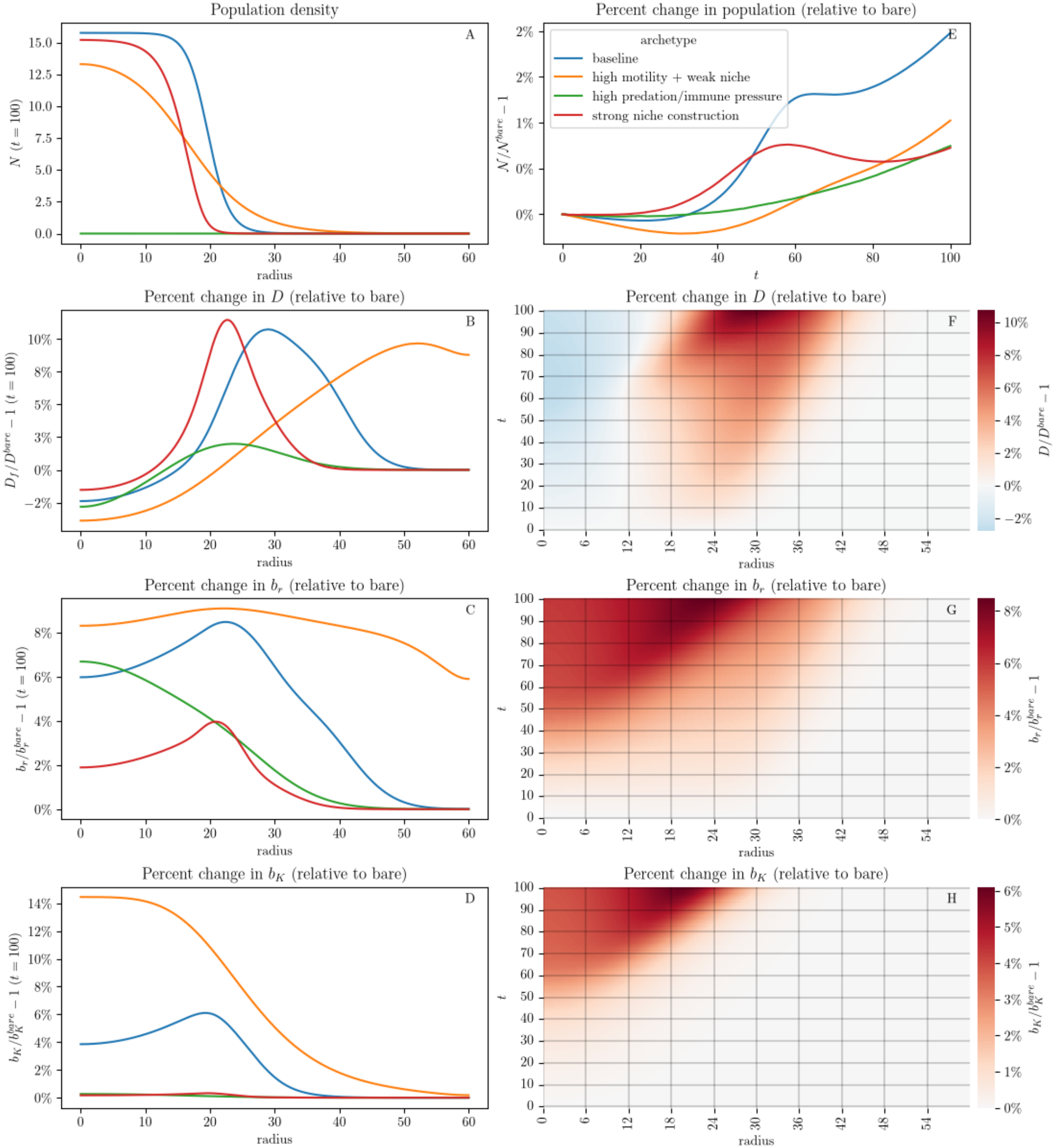
Impact of strategy evolution for the coupled PDE system. Fig. A depicts the density for the four archetypes introduced in Fig. 2. We observe that the “high predation” archetype is still in Allee failure, and the “high motility” wave has failed to maximize its carrying capacity relative to the “baseline”. Fig. B-D show the percent change in trait-resolved coefficients relative to their bare values. Fig. E shows the total population relative to its value at the same time point in the uncoupled model, indicating that allowing traits to evolve meaningfully changes the population size. Figs. F-H show the same percent change for the three coefficients, evolved across time and space.

In Figs. 3C-D we see the niche construction rates *b*_*r*_, *b*_*K*_ higher near the wavefront and tend to a non-zero constant near the origin. The fitness gradient for *b*_*r*_ has a contribution maximal where *N* is low (i.e., proportional to the 1 − *N* term in the logistic growth), and the fitness gradient for *b*_*K*_ increases where *E*_*K*_ is not saturated. Both effects imply increased *b*_*r*_, *b*_*K*_ near the wavefront, with evolution beyond the wavefront mitigated by the variance gate *γ*(*N* ).

Fig. 3E depicts how the total population *N*(*t*) compares to the total population *N*^bare^ in the uncoupled models. We observe a general upward trend in the percent change, indicating that the niche construction field enhancement and higher net motility on the front pushes up the population. Figs. 3F-H give a heatmap rendering of the scalar fields *D, b*_*r*_, *b*_*K*_ respectively, over time and radius, for the “baseline” archetype. We see the asymmetry for *D* develop early in the flow, while differentiation starts to become appreciable only at later timescales for *b*_*r*_ and *b*_*K*_ . As we further describe in Sec. 5, testing whether extensions and calibration of this model reproduces the edge-interior phenotype partitioning seen in invasive ductal carcinoma (Lloyd et al., 2016) at empirical timescales is an essential next step.

### Mapping Prairie Dog Town Features to Tumor Ecology

Taken in full, the PDE/G-function methodology should capture several empirically known strategies/phenotypes, including:

- Motility (*D*): the edge of a town/tumor selects for higher *D*; the interior selects for lower *D* and higher local cooperation. Polarized *D* maintains the bounded town.
- Niche construction rates (*b*_*r*_, *b*_*K*_ ): favored when the public-good return on niche expansion exceeds the cost of producing it. Free-riders/cheaters that consume but do not contribute can invade; mechanisms of kin structure and spatial viscosity stabilize cooperation. In our coupled PDE we do not yet enforce a cost for maximizing niche construction, and defer possible incorporation (e.g., the Warburg effect (Archetti and Pienta, 2019)) to future work.
- Public-goods production: angiogenic factors, exosome cargo, secreted enzymes; these raise *b*_*K*_ locally and select for cooperators at high local relatedness (Lloyd et al., 2014).
- Immune escape *ε*: favored where *m*_0_ is large; the escape parameter is the heritable trait that lowers *m*_eff_ for those who carry it. Allowing *ε* to vary according to strategy requires moving the PDE away from a diagonal covariance ***V***, so that motility *D* can influence *ε* beyond the drift contribution to the rate equations.
- Edge/interior strategy: distinct ESS phenotypes at the wavefront (proliferative, motile, immune-exposed) and in the interior (quiescent, hypoxia-tolerant, hypoxia-resistant); both are visible in invasive ductal carcinoma (Lloyd et al., 2016).
- Therapy resistance: under a treatment program, the G-function selects on traits that reduce *m*_eff_ or raise effective *E*_*r*_*/E*_*K*_ ; adaptive scheduling shapes that selection rather than letting maximum-tolerated dose select most strongly for the resistant strategy.

For each feature of prairie dog town ecology, we suggest the proposed tumor equivalent, the PDE parameter(s) most directly engaged, and a testable prediction (Table 1). Each row is intended as a falsifiable hypothesis.

**Table 1.** Mapping prairie dog town features to tumor ecology, with the most directly engaged PDE parameter(s) and a testable prediction. Each row operationalizes the bounded, engineered, town-like reading of tumor ecology as a falsifiable hypothesis.

| **Town Feature** | **Tumor Equivalent** | **PDE Locus** | **Testable Prediction** |
|---|---|---|---|
| Bounded colony with sharp edges | Tumor with distinct invasive front; edge-interior phenotype partitioning | Steep gradients in *N*, *E<sub>r</sub>*, *E<sub>K</sub>* near the wavefront; local *D* and *a* | Imaging-defined invasive front correlates with phenotypic discontinuity (Ki67, CAIX, HIF-1*α*, Glut1) at the 1-2 mm scale (Lloyd et al., 2016). |
| Spread far below intrinsic potential | Tumor volume growth ∼0.1–1.7%/day vs intrinsic 70–140%/day | *r*<sub>eff</sub> ≪ *r*, *K*<sub>eff</sub> ≪ *K* early in growth | Across solid tumors, realized radius versus intrinsic growth potential is well below 0.1; the gap is environmental and ecological, not genetic. |
| Niche engineering: burrows as public goods | Angiogenesis, ECM remodeling, acidification, exosome stromal reprogramming | *b<sub>r</sub>*, *b<sub>K</sub>*, and the dynamics of *E<sub>r</sub>* and *E<sub>K</sub>* | Knockdown of public-good producers is favored under cell-autonomous selection but disfavored under group-level selection (Aktipis et al., 2015). |
| Resource depression: clipped/bare vegetation | Hypoxia, glucose depletion, low pH within cores | Local *K*<sub>eff</sub> saturation; spatial fields *K*(*x*), *a*(*x*) | Resource depression scales nonlinearly with tumor radius; phenotype turnover at a scale set by oxygen diffusion (∼150 µm). |
| Food-safety tradeoff at edges | Edge cells proliferative/immune-exposed; interior cells quiescent/hypoxia-tolerant | G-function ESS as a function of local *E<sub>r</sub>*/*E<sub>K</sub>* (see Sec. 3) | Spatial transcriptomics shows coexisting strategies along a tradeoff axis between proliferation and stress tolerance. |
| Sentinel and alarm-call risk communication | Paracrine, exosomal, and immune-gradient signaling at tumor margins | Effective *a* and *m*<sub>eff</sub> modulated locally; spatial heterogeneity in *ε* | Disrupting margin signaling destabilizes edge phenotypes more than interior phenotypes. |
| Coteries/kin neighborhoods (∼2–10 related dogs) | Clonal patches of related cells within tumors | Spatial structure of strategies in the G-function | Spatial clonal mapping reveals patch sizes consistent with kin-structured cooperation; cooperation indices fall with patch heterogeneity. |
| Boom-bust dynamics from sylvatic plague | Sensitive-resistant turnover under therapy; immune flares; metabolic catastrophes | *m*<sub>eff</sub> dynamics; therapy as a controllable component of *m*<sub>0</sub> | Adaptive scheduling that preserves ”predator” pressure (sensitive-cell competition) sustains long-run control better than maximum-tolerated therapy. |
| Keystone effect disproportionate to biomass | Tumor effects on systemic immunity, cachexia, paraneoplastic syndromes | External host field coupling not captured by *D*, *K* alone | Removing small but central niche-engineering subclones yields disproportionate ecosystem-wide responses. |
| Spatial viscosity (limited dispersal) | Local cell-cell competition dominates over global mixing; metastasis as rare long-distance dispersal | Small *D*; failure of mean-field collapse of the PDE | Within-tumor evolutionary dynamics are better predicted by spatially explicit (lattice/PDE) G-function models than by mean-field models. |

### Therapeutic Implications: Steering an Ecosystem

Applying the PDE framework, the question of therapy becomes a question of which coefficient to perturb and when. The default oncology paradigm is to maximize cytotoxic kill. In PDE terms, that is one particular intervention on *m*_0_, applied at the maximum tolerable rate. The PDE shows that several other strategies may be available and often complementary.

#### Adaptive therapy as control of *m*_**eff**_

In adaptive therapy, treatment is dosed and timed to maintain a manageable population of treatment-sensitive cells that competitively suppress resistant cells (Gatenby et al., 2009). The phase I trial of adaptive abiraterone in metastatic castration-resistant prostate cancer reported a median progression-free survival of 32.7 months on adaptive scheduling versus 13.8 months in contemporaneous standard-of-care controls (Zhang et al., 2017a). The PDE/G-function combination makes the intuition explicit: continuous maximum *m*_eff_ collapses the sentinel-and-coterie structure and selects for low-escape, low-D, immune-evading variants; pulsed *m*_eff_ preserves community structure and constrains resistant lineages.

#### Boundary management: perturbing *a, m*_eff_, *b* at the front

Prairie dogs maintain town boundaries through behavior; tumors maintain invasive fronts through stromal and immune interactions. Treatments that operate at the boundary, by targeting margin-specific phenotypes (proliferative, hypervascular, immune-exposed) or the stromal niche that supports them, may halt expansion without triggering the boom-bust dynamics that pure cytotoxics provoke. In PDE terms, boundary-targeted therapy raises local *a* and *m*_eff_ and/or lowers local *b*_*r*_ and *b*_*K*_, slowing wave propagation without sweeping the interior.

#### Habitat modification: perturbing *K*_**eff**_ **and** *E*_*r*_, *E*_*K*_

If the tumor is an engineered habitat, modifying that habitat shifts the fitness landscape on which cancer cells play their G-function. Vascular normalization, pH buffering, hypoxia mitigation, and immune microenvironment reprogramming all modify the environment in the G-function and *K*_eff_ in the PDE rather than killing cells directly. The resulting phenotype shifts (Damaghi et al., 2021) may produce more durable control than direct cytotoxicity.

#### Public-goods disruption: perturbing *b*_*r*_, *b*_*K*_

Public goods such as angiogenic factors, secreted matrix-remodeling enzymes, and exosomal signals sustain cancer-cell communities. Brown and Vincent showed how shared cost/benefit dynamics can be destabilized by perturbing contribution incentives or benefit accessibility (Brown and Vincent, 2008; Aktipis et al., 2015). The town analogue is a burrow-system attack: removing the engineered substrate forces individual animals into less viable, exposed positions. Translationally, anti-angiogenics, exosome-pathway inhibitors, and stromal modifiers act on *b*_*r*_ and *b*_*K*_ .

#### Steering rather than eradicating

Adaptive therapy, PDE/G-function-based simulation, and evolutionary tumor boards (e.g., NCT04343365), are the operational form of steering the cancer ecosystem rather than always attempting eradication (Bukkuri et al., 2023; Zhang et al., 2017a). The town framework lends conceptual precision: managers of grasslands have learned that complete extirpation of prairie dogs collapses the broader ecosystem and that controlled coexistence preserves it (Davidson et al., 2012). The clinical analogue is durable disease control with preserved organismal function.

### Caveats and limits

First and foremost, the central limit of this analogy and model is that prairie dogs are social animals with cognition; cancer cells are not. Prairie dogs live in kin-based family groups (coteries), but they are not eusocial: there is no sterile worker caste, and most adults breed. Sentinel calls in prairie dogs are cognitive; “alarm” signaling in tumor margins is paracrine and exosomal. The PDE and G-function operate at the level of ecological function (risk concentration, edge maintenance, public-goods provision), not at the level of mechanism or organismal cognition. Similarly, cancer cells are somatic evolutionary units, not organisms.

The G-function framework treats heritable strategies of evolving units regardless of their organismal status. The PDE treats *N* as a density, agnostic to whether the units are organisms or cells. We also acknowledge that hematologic cancers and broadly disseminated metastatic disease do not fit this model. Leukemia, myeloma, and many lymphomas are clonal expansions in a circulating or marrow-resident compartment, not town-forming spatial communities; the spatial-diffusion term is the wrong primary mechanic for them. Late, broadly disseminated metastatic disease is closer to a multi-town landscape problem, naturally extended by coupling multiple PDE domains via rare long-range dispersal. The bounded town model applies most cleanly to localized and oligometastatic solid tumors.

It must be emphasized that the PDE model presented here is a conceptual one and is not calibrated to individual patients. The model is intended as an organizing mathematical framework, not as a patient-level forecasting tool. We do not identify the PDE coefficients from data here; the four archetypes in Fig. 2 are chosen to be qualitatively distinct, not numerically calibrated. Calibration from imaging time series, immune-cell density panels, and stromal/ECM markers is a natural next step, along with expanding to 3*D* dynamics, stochasticity, spatial heterogeneity, non-tumor population dynamics (e.g., rate equations for the predator/immune population), and alignment between the ecological and evolutionary timescales. Furthermore, the prairie dog model for tumor dynamics, like all mappings, has limitations. Sylvatic plague is a real, well-characterized pathogen of prairie dogs; we use it as an existence proof that engineered, bounded communities have characteristic vulnerabilities, but do not characterize therapy as a plague.

## Conclusion

If the prairie dog town is the right ecological model for a solid tumor (bounded, engineered, spatially structured, edge-organized, keystone in effect, and orders of magnitude slower than its intrinsic potential), the implications run beyond tidier metaphors. Implications include a strong prior against eradication-only therapy in tumors capable of internal regulation; a framework for a clinical research program that maps edge-interior phenotype gradients prospectively, in real patients, before and during therapy; a modelling program that builds patient-specific PDE/G-function pairs and uses them to plan adaptive scheduling; and an institutional change in how we structure tumor boards. Cancer’s planet earth is the patient. We should manage it like ecologists, not like exterminators.

The grassland prairie has lost more than 95% of its prairie dogs over the last century, and with them much of the ecology around which the High Plains evolved (Davidson et al., 2012). We have learned, slowly and at cost, that erasing keystone communities erases ecosystems. We may yet learn the same lesson from cancer: that the best long-run outcomes come not from killing every last cancer cell, but from steering the cancer’s ecology (its engineered habitat, its edge structure, its public goods, its predator-prey balance) toward a state in which the host can persist. Tumors, like prairie dog towns, are not nature’s mistake. They are nature, behaving exactly as ecology and evolution predict. Our therapies should match.

## Code availability

The code for the companion simulators and figure reproduction is hosted at https://github.com/cancer-ecology-center/tumor-ecology-models. Companion simulators can be found at https://cancer-ecology-center.github.io/tumor-ecology-models/.

## Author contributions statement

All authors conceptualized the Perspective. KJP and JSB drafted the manuscript; SRA and GAH contributed to the eco-evolutionary framing, the PDE formulation, and the G-function presentation. All authors edited and approved the final version. AI tools were used to review language and formatting for the manuscript, as well as generating a subset of the simulation code. The authors take full ownership and accountability for the final manuscript and code fidelity.

## Acknowledgments

The IMC-13 lecture “Of Prairie Dog Towns and Tumors” delivered by JSB at the American Society of Mammalogists Annual Meeting (Anchorage, July 2023) provided the central framing developed here.

## Appendix A: Derivation of Trait-coupled PDE

Here we give a full derivation of Eqs. 9-12 in the main text. Let (***x***, *t*) = (*x, y, t*) ∈ *D* × *T* denote spacetime, where *D* ⊆ ℝ^2^ is the spatial domain and *T* ⊆ ℝ^+^ denotes the time domain. We set the strategy space *S* ⊆ ℝ^3^ and define for each (***x***, *t*) ∈ *D* × *T* a multivariate Gaussian distribution *φ*(***u, V*** ) with mean ***u*** ∈ S and small, constant diagonal covariance ***V*** . Then for trait ***v*** the trait-resolved population density is given by *n* = *Nφ*(***v***; ***u, V*** ).

We further assume that a subset of coefficients in the PDE depend on the local trait distribution; in particular, we set *D, b*_*r*_, and *b*_*K*_ to depend on focal strategy ***v***. We choose element-wise logistic maps *L*_*i*_ : *S* → [0, 1] such that when ***v*** = (0, 0, 0) the bare coefficients are recovered; i.e., *D*(*v*_0_) = *L*_0_(*v*_0_) = 2*D*_bare_*/*(1 + exp(−*k*_0_*v*_0_)), with equivalent formulas for *b*_*r*_ and *b*_*K*_ . Here *k*_*i*_ sets the steepness of the logistic curve: higher *k*_*i*_ implies less deviation from the mean strategy is necessary to shift the coefficient. The use of a logistic map is primarily to bound deviation from the bare coefficients without violating the Gaussianity of distributions in trait space at each spacetime point. We leave as future work exploring other mappings from an trait space to PDE parameters. We also enhance the *E*_*j*_ fields to incorporate contributions from the focal strategy, as

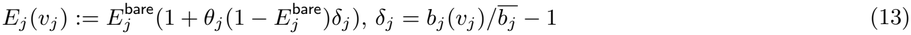

for *θ*_*j*_ ∈ [0, 1] as a retained share of the public good generated by the niche field *E*_*j*_. The time evolution of the trait-resolved density is then given by

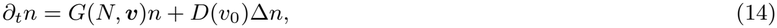

where

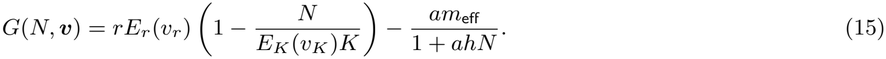

Note that the diffusion *D* does not enter the G-function. Rather, *D* is a function of trait *v*_0_, and therefore only implicitly a function of (***x***, *t*).

We integrate Eq. 14 over ***v*** to recover the PDE for the population density *N* . Let ⟨*f* ⟩ := ∫ *fφd****v***; i.e., averaging a function with respect to the trait measure. We make use of two equations valid for the *φ* Gaussian assumption:

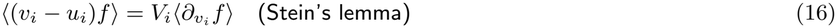

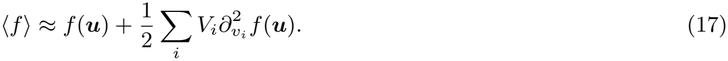

Stein’s lemma follows from the fact that ∂_*v*ᵢ_ *φ* = −(*v*_*i*_ − *u*_*i*_)*φ/V*_*i*_, and so we have

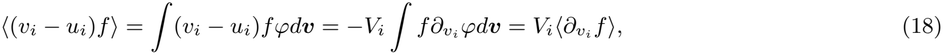

where the last equality follows from integration by parts and *φ* vanishing at infinity. Eq. 17 comes from a Taylor expansion of *f* and noting that ***V*** = ⟨(*v*_*i*_ − *u*_*i*_)(*v*_*j*_ − *u*_*j*_)⟩, by definition. We then define the trait averaged diffusion fields and their derivatives as

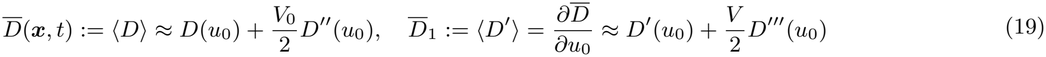

The equivalence of 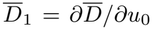 follows from Stein’s lemma after pulling the derivative through the integral. We use similar notation for 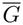 to denote expanding *G* to first order in ***V*** .

We can integrate over trait space to recover the rate equation for the population *N* . The left hand side becomes

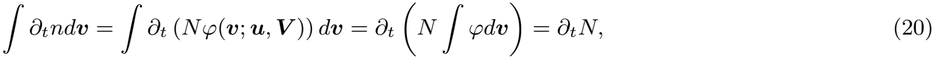

while the right hand side becomes

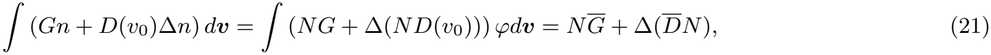

Thus we have

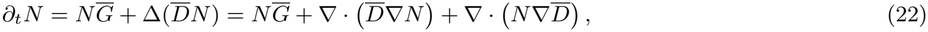

where the second divergence corresponds to an advective flux 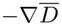. The diffusion field has to remain inside the Laplacian due to its implicit dependence on (***x***, *t*).

To compute the rate equations for the trait distribution ***u***, we multiply Eq. 14 by *v*_*i*_ and integrate over ***v***. We have via application of Eq. 16

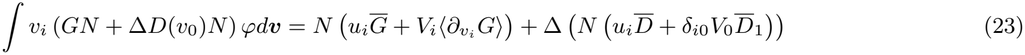

where *δ*_*i*0_ stems from the fact that *D* depends only on the zeroth component of ***u*** and ***v***. This then implies

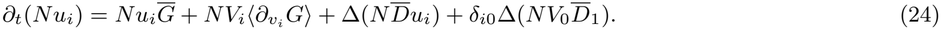

But from Eq. 22 we know

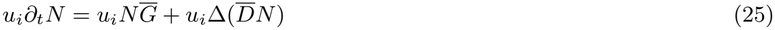

Subtracting from Eq. 24 and using the product rule gives

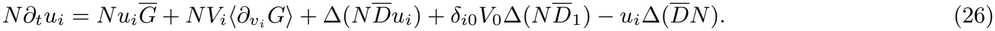

We need two final identities

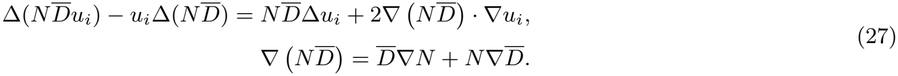

Collecting terms yields

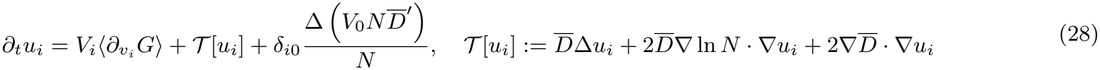

Given we divide by *N* there is an assumption that *N* is strictly non-zero everywhere, which is satisfied for the diffusion equation after *t* = 0 (and it is also satisfied in our simulation by using a Gaussian initialization). In practice, we add a regularizer to the ln *N* term (∇ ln *N* = ∇*N/N* ) to avoid divergences.

The remaining steps needed to support a simulation via packages like pypde amount to expanding derivatives and the weighted Laplacian. In our implementation we keep terms up to second order in *V*_*i*_. In the main text we collapse the dispersal/transport terms in ∂_*t*_*u*_*i*_ into an operator *T*[*u*_*i*_] that omits the spatial sorting specific to *u*_0_.

In the absence of diffusion *D* = 0 or diffusive equilibrium in some region of *D* for some sufficiently long time interval *T*, the spatial terms can be ignored, leaving

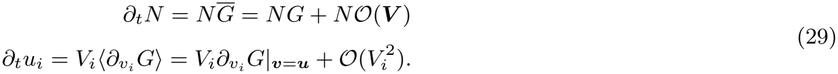

Taylor expansion of the trait-averaged derivative of the G-function yields ⟨∂_*vi*_*G*⟩ = ∂_*vi*_*G*|_***v***=***u***_ + *O*(***v***), by Eq. 17 above. Keeping the leading term for ∂_*t*_*N* and to first order in *V*_*i*_ for ∂_*t*_*u*_*i*_ recovers the G-function formalism described in the main text.

The final aspect of our derivation is that, for computational reasons, we include a “variance gate” *γ*(*N* ) := *N/*(*N* +*N*_*c*_) for some *N*_*c*_ 10^−4^ to mitigate the evolution of trait space far from the wavefront where no population exists. To see why this occurs, note that in Eq. 29 ∂*G/*∂*E*_*r*_ scales with 1 − *N* and is therefore maximal beyond the wavefront. Left unchecked, the trait distribution would evolve absent any meaningful population. The consequence of this choice is that 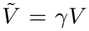 must be retained inside the Laplacian terms, whereas before *V*, being constant, could be pulled out of the Laplacian. This is relevant only for the spatial sorting term; in Appendix C we discuss other choices to handle the “atto-fox” problem that manifests here.

## Appendix B: Model Parameters

In the main text we highlight four archetypes that exhibit qualitatively different behavior with respect to wavefront velocity, total population evolution, and niche field construction and lead/lag with respect to the density. Here we enumerate the parameters and simulation grid assumptions; further details on reproducing figures from the main text are given in Appendix D. Note that *K* is dynamically set at 50 times the largest value of the initial population density (i.e., at the origin), after normalizing to the user-specified total population seed *N*_*init*_.

The following table enumerates presets for the trait coupling and grid settings. Note that for the main text we used a Gaussian initial distribution with mean set by *r*_*c*_ and subsequently normalized the population density so that N := ∫*NdA* = *N*_*init*_. The coupled simulator leverages the pypde package with an adaptive forward Euler solver.

## Appendix C: PDE Computational Limitations

Here we two of the computational limitations and theoretical extensions of the approach given in the main text.

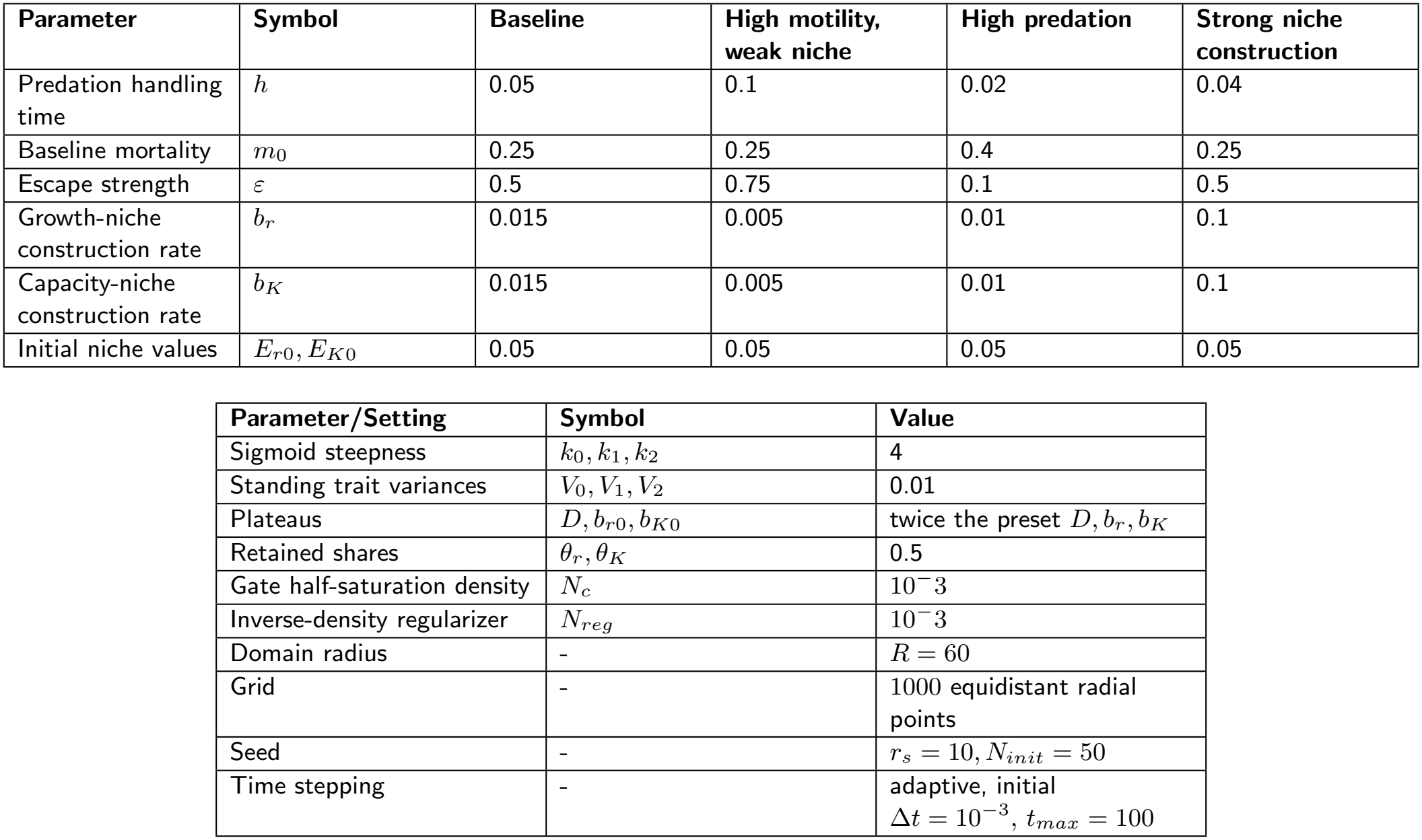

| **Parameter** | **Symbol** | **Baseline** | **High motility, weak niche** | **High predation** | **Strong niche construction** |
|---|---|---|---|---|---|
| Predation handling time | *h* | 0.05 | 0.1 | 0.02 | 0.04 |
| Baseline mortality | *m*<sub>0</sub> | 0.25 | 0.25 | 0.4 | 0.25 |
| Escape strength | *ε* | 0.5 | 0.75 | 0.1 | 0.5 |
| Growth-niche construction rate | *b*<sub>*r*</sub> | 0.015 | 0.005 | 0.01 | 0.1 |
| Capacity-niche construction rate | *b*<sub>*K*</sub> | 0.015 | 0.005 | 0.01 | 0.1 |
| Initial niche values | *E*<sub>*r*0</sub>, *E*<sub>*K*0</sub> | 0.05 | 0.05 | 0.05 | 0.05 |
| **Parameter/Setting** | **Symbol** | **Value** |  |  |  |
| Sigmoid steepness | *k*<sub>0</sub>, *k*<sub>1</sub>, *k*<sub>2</sub> | 4 |  |  |  |
| Standing trait variances | *V*<sub>0</sub>, *V*<sub>1</sub>, *V*<sub>2</sub> | 0.01 |  |  |  |
| Plateaus | *D*, *b*<sub>*r*0</sub>, *b*<sub>*K*0</sub> | twice the preset *D*, *b*<sub>*r*</sub>, *b*<sub>*K*</sub> |  |  |  |
| Retained shares | *θ*<sub>*r*</sub>, *θ*<sub>*K*</sub> | 0.5 |  |  |  |
| Gate half-saturation density | *N*<sub>*c*</sub> | 10<sup>−</sup>3 |  |  |  |
| Inverse-density regularizer | *N*<sub>*reg*</sub> | 10<sup>−</sup>3 |  |  |  |
| Domain radius | - | *R* = 60 |  |  |  |
| Grid | - | 1000 equidistant radial points |  |  |  |
| Seed | - | *r*<sub>*s*</sub> = 10, *N*<sub>*init*</sub> = 50 |  |  |  |
| Time stepping | - | adaptive, initial Δ*t* = 10<sup>−3</sup>, *t*<sub>*max*</sub> = 100 |  |  |  |

### Spatial Heterogeneity and Polar Coordinates

In the main text we set all initial fields to be radially symmetric. This permitted use of polar coordinates and a reduction of dimensions necessary to simulate. Radial symmetry also enforces a second von Neumann boundary condition at the origin. Despite the radial symmetry enforcement, the numerics supports the qualitative picture of wavefront propagation, niche construction, and the differentiation of phenotypes in the coupled PDE. To assess the stability of the coupled PDE under the radial assumption, we performed two tests.

The first test was to confirm that running the simulation in Cartesian coordinates under the same initialization has no impact on the results. Fig. 4 shows the population density in the plane, along with the percent change in *D* relative to its bare value (top row); we observe the same net negative relative change in the interior. The bottom row diagnoses the deviations in *R*(*θ*) − *R̅* (*R̅* measured with respect to the density centroid) and the modes of *R*(*θ*) (*a*_*m*_ denotes the Fourier coefficients of the relative change from mean radius *R̅*(*t*), along with the final density azimuthally averaged about the centroid (bottom row). The fluctuations *a*_*m*_ indicate little to no angular dependency emerging during the flow, though the *m* ∈ (4, 8) modes show increasing strength at later times. This 4*n*-fold signal is a symptom of the discretizations used, particularly the square grid, the finite difference stencil for the Laplacian, and the square boundary conditions.

**Figure 4.**
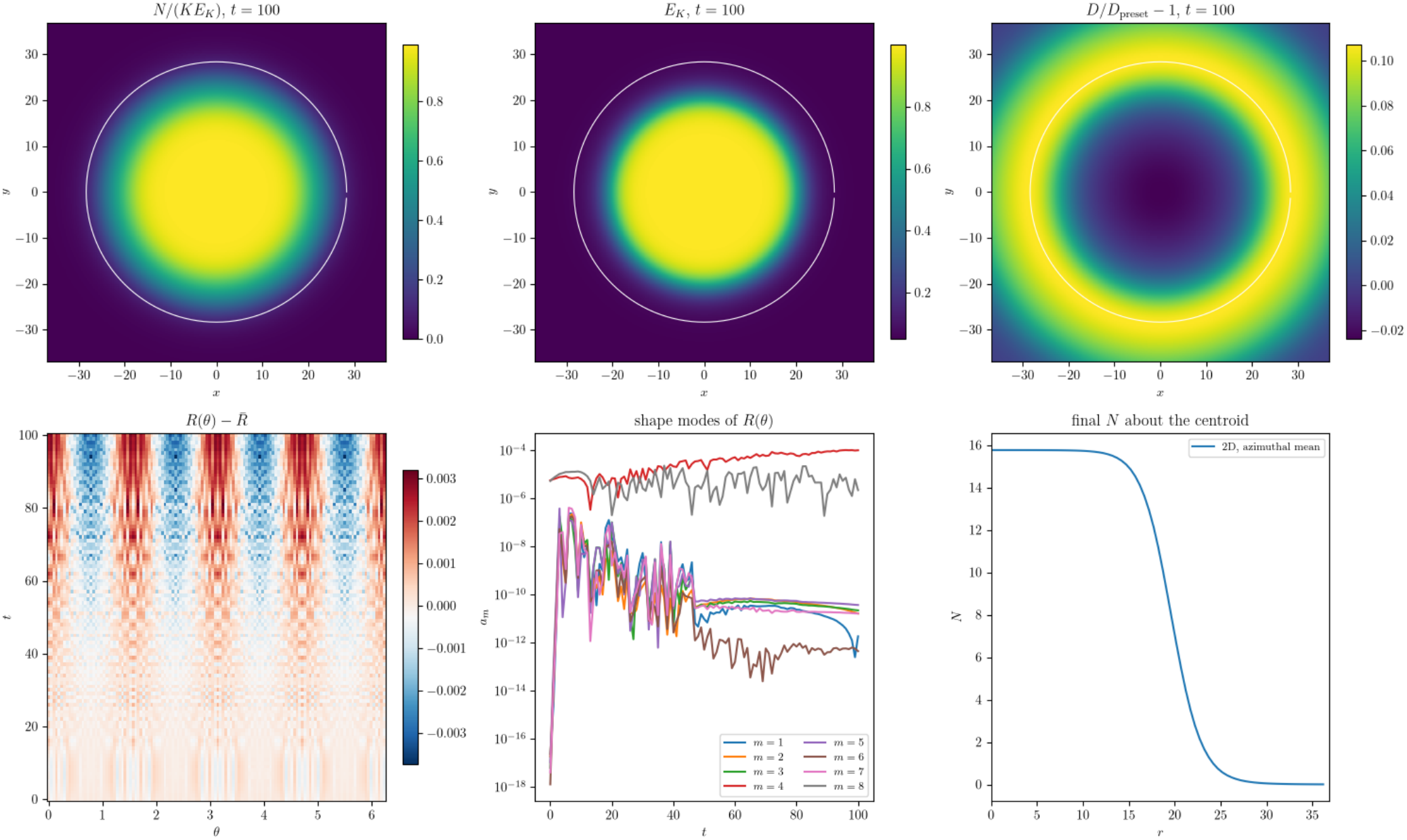
Cartesian results for the radially symmetric model. We initialize to the “baseline” archetype as given in the main text. Top row depicts the relative population density, *E*_*K*_ field, and relative change in diffusion *D* as *t* = 100. Bottom row depicts the angular difference from azimuthally mean wavefront radius *R̅* over time, along with the Fourier coefficients *a*_*m*_ and the final population distribution.

The second test was to initialize with a spatially heterogeneous population density and confirm that the phenotype differentiation was still observed. Fig. 5 depicts the same statistics as in Fig. 4. While the Fourier coefficients *a*_*m*_ have substantially more structure as a consequence of the initial distribution, the relative change in diffusion *D* is still negative in the interior, confiming our simulation captures the spatial sorting implied by theory.

**Figure 5.**
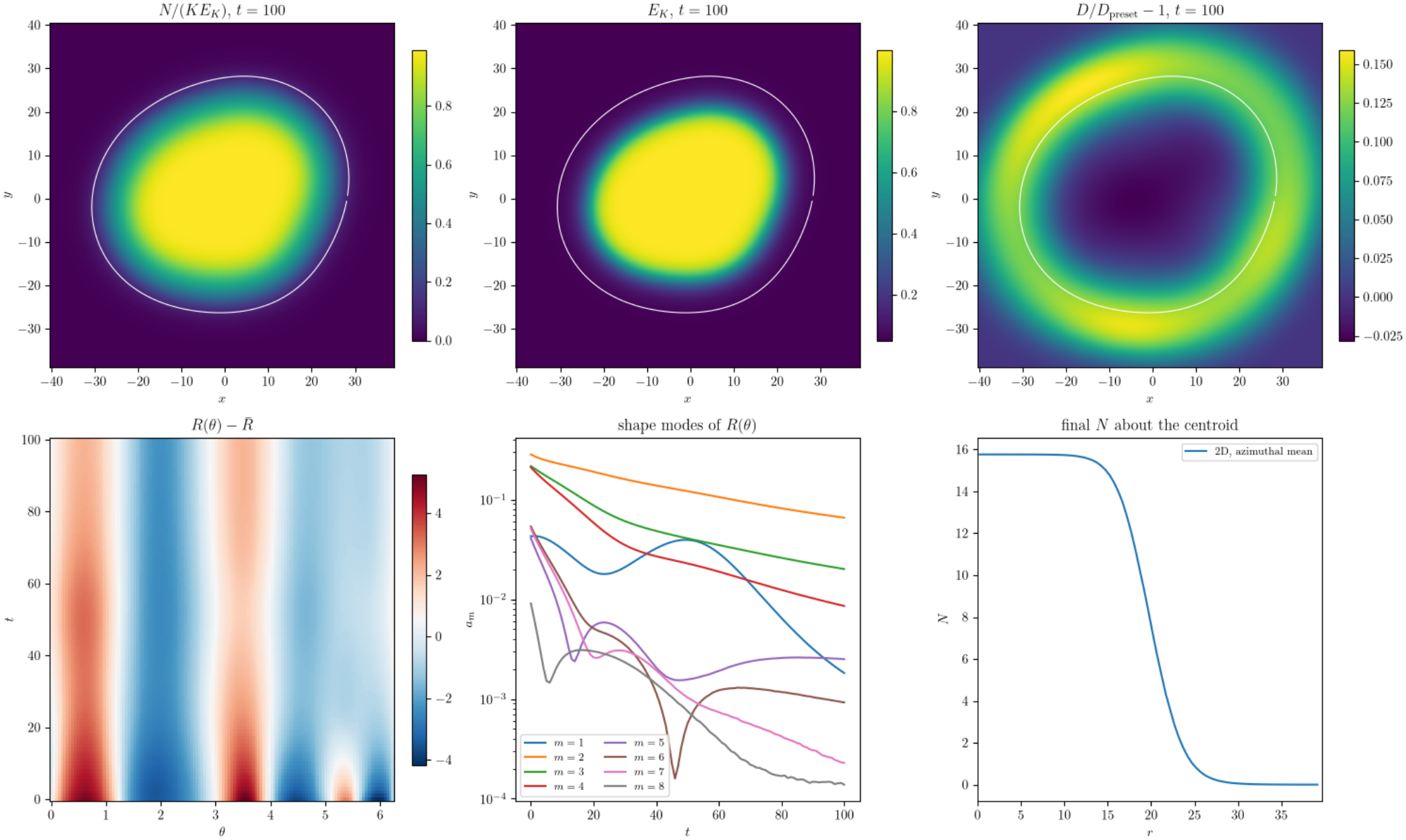
Same statistics as in Fig. 4, but the initial distribution is a sum of three elliptic Gaussians.

### “Atto-fox” mitigation

Continuous models pose numerical difficulties when infinitesimal population densities have a disproportionate impact on dynamics, both with respect to spatial and trait/strategy evolution. This is especially true for trait evolution, as the fitness gradient is already on a per capita basis, and therefore some of the density dependence is absent from the outset. In our G-function population enters affinely in the logistic term and inversely in the Holling term. This implies that the *b*_*r*_ term’s fitness gradient has a contribution maximal when *N* is vanishingly small, which then leads to traits evolving far beyond the wavefront before there’s a population to support it. In our approach we mitigate this effect via a “variance gate” *γ*(*N* ) := *N/*(*N* + *N*_*c*_) which reaches O(1) only when the density becomes comparable to *N*_*c*_. This is a phenomenological choice meant to forestall un-physical effects and is not derived from theoretical considerations. The “atto-fox” problem and variants has been addressed through several different methods. One approach is to either explicitly set rate equation for *V* (c.f., Eq. 3 in (Shirani and Miller, 2022)), or couple genetic variance the drift noise in a stochastic formulation (c.f., Eq. 1 in Ref. (Polechová and Barton, 2015)). In Ref. (Shirani and Miller, 2022) the authors propose reframing the PDE as a “moving boundary” problem with the domain restricted to where *N* (***x***, *t*) *>* 0. This then forces appropriate dynamics and constraints for the boundary location and velocity. In the same vein, other works set the reaction term (logistic + predation, in our model) to zero for a cutoff *ϵ* ≈ 1*/N* (Benguria et al., 2010).

## Appendix D: Figure Reproducibility and Companion Simulators

To make the conceptual models transparent, teachable, and inspectable, the repository hosts via Github Pages both a G-function simulator and uncoupled PDE simulator (https://cancer-ecology-center.github.io/tumor-ecology-models), along with the code to reproduce Figs. 1 and 3 in the main text (https://github.com/cancer-ecology-center/tumor-ecology-models). Consult the README.md at root for how to configure dependencies and generate the figures.

The G-function simulator implements a toy but interpretable *G*(*v*; *u, x, E*) along the strategy axis *v* ∈ [0, 1], from cooperative (*v* = 0) to motile (*v* = 1), with environmental knobs for carrying capacity, competition, habitat quality, disturbance, public-goods provisioning, edge risk, motility cost, and therapy. It supports five preset ecological scenarios, real-time fitness landscape plotting, trajectory simulation, and exporting. The uncoupled PDE simulator implements the equations on a 2*D* lattice where readers can adjust any of the parameters in Eqs. 1-3 in the main text, as well as config parameters (grid size, seed size, etc.). It includes heatmap visualization of *N, Er*, and *E*_*K*_, time-series of front radius and integrated population, and analogues to the four instructive parameter combinations shown in Fig. 1 as one-click presets. Differing choices for initial distribution impact the diffusive flux at short-to-intermediate timescales.

Both simulators are teaching and exploration tools intended to make the model manipulable by non-modelers. Neither is calibrated to a specific patient, tumor type, or trial; neither is a clinical decision aid. Their purpose is to lower the activation energy for clinicians, ecologists, and trainees to interact with the formal core of the town-as-tumor reading and to test their own intuitions. We invite readers to fork, extend, recalibrate, and break the model.

